# Nuclear-Mitochondrial DNA Mismatch Induces Depot-Specific Gene Expression in White Adipose Tissue of Male Mice

**DOI:** 10.64898/2026.12.10.772275

**Authors:** Mia S Wilkinson, Abhishek Shastry, Jamie L Turner, Jayne S Kang, Charles CT Hindmarch, Scott W Ballinger, Kimberly J Dunham-Snary

**Affiliations:** Department of Medicine, Queen’s University, Kingston, Ontario, Canada; Rowan-Virtua School of Osteopathic Medicine, Stratford, New Jersey, USA; Department of Biomedical and Molecular Sciences, Queen’s University, Kingston, Ontario, Canada; Queen’s CardioPulmonary Unit, Queen’s University, Kingston, Ontario, Canada; Department of Pathology, University of Alabama at Birmingham, Birmingham, Alabama, USA

**Keywords:** adipose tissue, obesity, transcriptomics, mitochondrial DNA, gene expression

## Abstract

This study aimed to define the contribution of mitochondrial DNA (mtDNA) variation to white adipose tissue (WAT) depot-specific gene expression, adipocyte morphology, and CMD risk in male mice.

Mitochondrial-Nuclear-eXchange (MNX) mice, with reciprocally exchanged nuclear DNA (nDNA)/mtDNA genotypes, were used to isolate mtDNA-specific effects. Six-week-old male CMD-resistant C3H/HeN, CMD-prone C57BL6/J, and their MNX counterparts were fed control or high-fat diet (HFD) for six weeks. RNA sequencing compared subcutaneous (sWAT) and visceral (vWAT) transcriptomes; π-scoring was used to robustly identify differentially expressed genes. Immunohistochemistry was used to determine adipocyte area.

Gene expression and adipocyte area varied by strain and diet. vWAT had larger adipocytes than sWAT, with differences in hypertrophy exacerbated by HFD in C57^n^ strains but attenuated in C3H^n^ strains. Hypertrophy was primarily driven by nuclear genetic background. Transcriptomic profiles were dependent on nDNA:mtDNA combination and were substantially altered by nuclear-mitochondrial mismatch. HFD generally reduced transcriptional distinctness between depots, although this effect was not uniform across genotypes.

Nuclear genetic background governs depot-specific adipocyte hypertrophy; mtDNA variation influences the transcriptional signatures distinguishing depots, suggesting WAT morphology does not fully resolve molecular mechanisms tied to CMD risk, with mtDNA contributing to the metabolic and inflammatory context of WAT independent of adipocyte size.

## Introduction

Cardiometabolic diseases (CMDs) are characterized by a myriad of metabolic abnormalities that increase the risk of cardiovascular disease (CVD) and type II diabetes mellitus (T2DM), leading causes of mortality and morbidity worldwide^1,2^. Obesity is a major risk factor for CMD, although fat distribution rather than total fat mass is a more reliable predictor of metabolic disease development and progression^3^. Differential disease risk linked to fat distribution can be attributed to intrinsic differences between distinct white adipose tissue (WAT) depots, namely visceral versus subcutaneous WAT^4^.

Visceral WAT (vWAT), found surrounding internal organs, and subcutaneous WAT (sWAT), found under the skin, have fundamental differences that contribute varying degrees of pathogenicity^4^. Compared to sWAT, vWAT is more cellular, vascular, and innervated, containing more inflammatory and immune cells and a greater proportion of large adipocytes^5^. Adipocyte size is associated with distinct metabolic profiles: large adipocytes are often insulin-resistant and hyper-lipolytic, whereas small adipocytes are typically more insulin-sensitive and exhibit high avidity for free fatty acid and triglyceride uptake, preventing their deposition in non-adipose tissues^5^. In human obesity, only vWAT adipocyte size correlated with insulin resistance and other metabolic parameters whereas sWAT adipocyte size did not, suggesting hypertrophy is not always associated with negative metabolic consequences depending on the WAT depot^6^. Additionally, preadipocyte replication and differentiation occur more slowly in vWAT than in sWAT^7^. Overall, these structural and functional differences between WAT depots contribute to the greater pathogenicity of vWAT.

The mass of vWAT, but not the mass of sWAT or total fat mass, is correlated with insulin resistance and increased risk of CVD, and predicted visceral adiposity is associated with numerous CMDs including hypertension, prediabetes/diabetes, hypercholesterolemia, and hypertriglyceridemia^7,8^. vWAT produces more pro-inflammatory cytokines than sWAT both due to inflammatory immune cell infiltration and adipokine production^9,10^, contributing to low-grade, chronic inflammation, a condition characteristic of early CMD^11^. Interestingly, the removal of epidydimal WAT, often used to represent vWAT in rodents, increases glucose tolerance, reduces obesity-associated insulin resistance, improves lipid profiles, and reduces levels of circulating pro-inflammatory cytokines^12,13^. Conversely, removal of inguinal WAT, often used to represent sWAT in rodents, exacerbates metabolic dysfunction in obese mice, elevating portal plasma insulin and leptin levels above that of control obese mice^14^.

Despite therapeutic advances, CMD incidence remains high and susceptibility varies across populations, even after accounting for social and lifestyle factors^15,16^. Individuals of differing ancestral backgrounds also distribute excess WAT preferentially among depots, but the mechanisms remain incompletely understood^17,18^. Because human mtDNA sequence varies with maternal ancestry and has been associated with mitochondrial function and disease susceptibility^19–23^, mtDNA may contribute to variation in CMD risk not explained by nuclear gene expression alone^24^. However, its role in depot-specific adipose biology remains unclear.

Mitochondria are cellular compartments involved in metabolism through regulation of energy homeostasis and possess their own DNA^25^. mtDNA is a double-stranded, closed circular genome that encodes 13 polypeptides essential for mitochondrial function^25^; the nuclear genome encodes the remaining proteins needed, so the organelle itself represents a complex symbiotic relationship between two distinct genomes^26^. Isolating effects driven by mtDNA on complex disease susceptibility and pathogenesis is difficult in humans^27^; mechanisms through which mtDNA background influences CMD susceptibility must therefore be investigated preclinically. Two distinct strains of *Mus musculus*, the CMD-prone C57BL/6J (C57 WT) and the CMD-resistant C3H/HeN (C3H WT), are used to model CMD preclinically **(Supplementary Figure S1A)**^28^. These mice have differing mtDNA sequences that segregate with susceptibility to diet-induced CMD **(Supplementary Figure S1B)**^29^. To isolate effects driven by mtDNA, these strains underwent embryonic pronuclear exchange to create two strains of mice, termed <u>M</u>itochondrial-<u>N</u>uclear e<u>X</u>change (MNX) mice, that harbour opposing nuclear and mitochondrial genomes (C3H^n^:C57^mt^ “C3H MNX” and C57^n^:C3H^mt^ “C57 MNX”)^30^.

Previous work in this model has shown that mtDNA sequence can influence cellular bioenergetics, mitochondrial oxidant generation, glucose metabolism, and insulin sensitivity^27,31,32^. We have previously demonstrated that nuclear-mitochondrial genetic mismatch significantly modulates metabolic efficiency and body composition^27^. Briefly, MNX mice exhibit strain- and diet-dependent differences in metabolic efficiency, weight gain, and adiposity, with C3H mtDNA conferring protective effects under high-fat diet (HFD) conditions. Comparative RNA sequencing (RNASeq) analyses further revealed that mtDNA drives substantial transcriptomic remodeling in WAT, indicating that neither nuclear nor mitochondrial genetics unilaterally govern gene expression^27^.

These findings prompted investigation into differences *between* WAT depots in the MNX model, assessing how the distinct natures of sWAT and vWAT are altered by nuclear-mitochondrial mismatch and HFD exposure. Herein, we assess differences in adipocyte hypertrophy between WAT depots and aim to contextualize these findings by evaluating differential gene expression profiles between sWAT and vWAT depots, represented by inguinal and epididymal fat pads, respectively.

## Methods

### Animals

All animal procedures were approved by Institutional Animal Care and Use Committee of the University of Alabama Birmingham (Protocol #120909485); no new animal experiments were performed for the present study. Animals used for RNA sequencing and adipose tissue collection were generated within the wild-type (WT, C57^n^:C57^mt^ and C3H^n^:C3H^mt^) and mitochondrial-nuclear exchange (MNX, C57^n^:C3H^mt^ and C3H^n^:C57^mt^) mouse colonies at the University of Alabama at Birmingham, as previously described^27^. WT and MNX colonies are maintained by breeding WT males to both WT and nDNA-matched MNX females to minimize paternal genetic variation. Due to maternal inheritance of mtDNA, all offspring of MNX females inherit the MNX genotype. All mice had their mtDNA haplotype confirmed via SNP analysis^22^. Only male mice were included in the original experimental cohort, as females were required for colony maintenance.

The present study involves secondary analysis of previously generated RNA sequencing data and previously acquired (unpublished) histological images.

### Diet

In the original experimental cohort^27^, male mice were provided food and water *ad libitum* for the duration of the study. WT and MNX male mice were weaned at three weeks of age onto experimental control diet (10% kcal fat, 35% kcal sucrose; D12450B, Research Diets, New Brunswick, NJ) until six weeks of age. At six weeks old, mice were randomized and either continued control diet or were switched to a high fat diet (45% kcal, 17% kcal sucrose; D12451, Research Diets, New Brunswick, NJ) until euthanasia at 12-13 weeks of age. Body weight was recorded weekly beginning at 5 weeks of age.

### Tissue Collection

In the original study^27^, inguinal sWAT and epididymal WAT, referred to throughout this study as vWAT, were harvested. Tissues for RNA sequencing were stored in RNALater Stabilization Reagent (Thermo Fisher Scientific, Waltham, Massachusetts, USA) or flash-frozen in liquid nitrogen for downstream frozen sectioning and histological analyses.

### Adipose Tissue Histology

Snap-frozen adipose tissues were frozen-sectioned and stained with hematoxylin and eosin (H & E), as previously described^33^. Image acquisition was performed using a Leica DM6000 epifluorescence microscope with Simple-PCI software (Compix, Cranberry Township, PA, USA). For the present study, archived histological images were analyzed to quantify adipocyte area. Adipocyte area (a measure of hypertrophy) was quantified with the Adiposoft plugin for ImageJ^34^. For each strain and diet group, archived images from n=3 animals were analyzed for each depot, with five fixed fields of view examined per animal per depot at the same magnification. Quantification was field-based, and all adipocytes identified by Adiposoft within each field were included rather than selecting a predetermined number of cells. Across the 240 images analyzed, an average of 25 +/-13 adipocytes were quantified per image, corresponding to approximately 125 adipocytes per animal per depot. The mean adipocyte area across the five fields was calculated for each animal and used as the biological replicate (n=3 per group). Because sWAT and vWAT measurements were obtained from the same animals, within-group depot comparisons were performed using paired, one-tailed t-tests. The directional hypothesis, based on previous rodent literature, was that vWAT adipocytes would be larger than sWAT adipocytes. No directional hypothesis was specified for the effect of mtDNA substitution. Data are presented as mean ± SD of biological replicates. Adipocyte size quantification was performed *de novo* for this study and was not previously reported.

### RNA Sequencing Analysis

RNASeq was performed as previously described^27^. For the present study, raw WAT RNASeq data was downloaded from NCBI’s GEO database (accession number GSE86826) using the batch SRA toolkit (version 2.9.4). Using the Linux environment, quality control was performed on the data using the packages FastQC (version 0.11.9) and MultiQC (version 1.11). The trimmed reads files were then aligned to the *Mus musculus* reference genome (GRCm39) using STAR (version 2.7.9a), and aligned reads were counted using HTSeq (version 2.0.1). Comparative analysis of groups was performed in the R environment using DESeq2 (version 1.46.0), using Wald’s test. Differential gene expression analysis in DESeq2 is based on a negative binomial Generalized Linear Model. Counts were normalized using DESeq size-factors by adjusting read counts according to the library sizes/sequencing depths across samples and used as input. Comparative transcriptome analyses were performed by making pairwise contrasts between sWAT and vWAT baseline gene expression within each strain, as well as upon dietary response. Baseline comparisons were performed in each strain by defining transcriptome profiles for each tissue in control animals and comparing them to identify differentially expressed genes (DEGs). For analyzing dietary response, transcriptome profiles for each tissue within a strain in HFD-fed animals were compared to identify diet-induced DEGs. Genes were interpreted as significantly differentially expressed if the Benjamini-Hochberg adjusted p-value (p-adj) is reported as <0.05. To delineate the most relevant DEGs from the gene lists generated from DESeq2, π-scores were calculated as described^35^, given φ_i_ and p_i_, log_2_fold-change (log_2_FC) and p-adj of the i-th gene resulting from a hypothesis test, respectively, π-score was defined as:

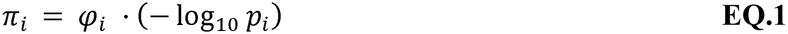

Where π-values are non-negative, and the larger the value, the more substantial the gene expression change. Gene lists were also used for Gene Ontology (GO) functional enrichment analysis to determine Biological Process, Molecular Function, and Cellular Compartment categories using ClusterProfiler (version 4.14.4).

## Results

### Adipocyte Hypertrophy Analysis

Adipocytes were significantly larger in vWAT than sWAT in all groups except HFD-fed C3H WT and C3H MNX mice, which showed nonsignificant trends in the same direction **(Figure 1**, **Table 1)**. HFD increased the between-depot difference in both C57n strains but reduced it in both C3Hn strains, irrespective of mtDNA background. The largest diet-associated shifts occurred in C57 WT and C3H MNX mice and were in opposite directions **(Table 1)**.

**Figure 1.**
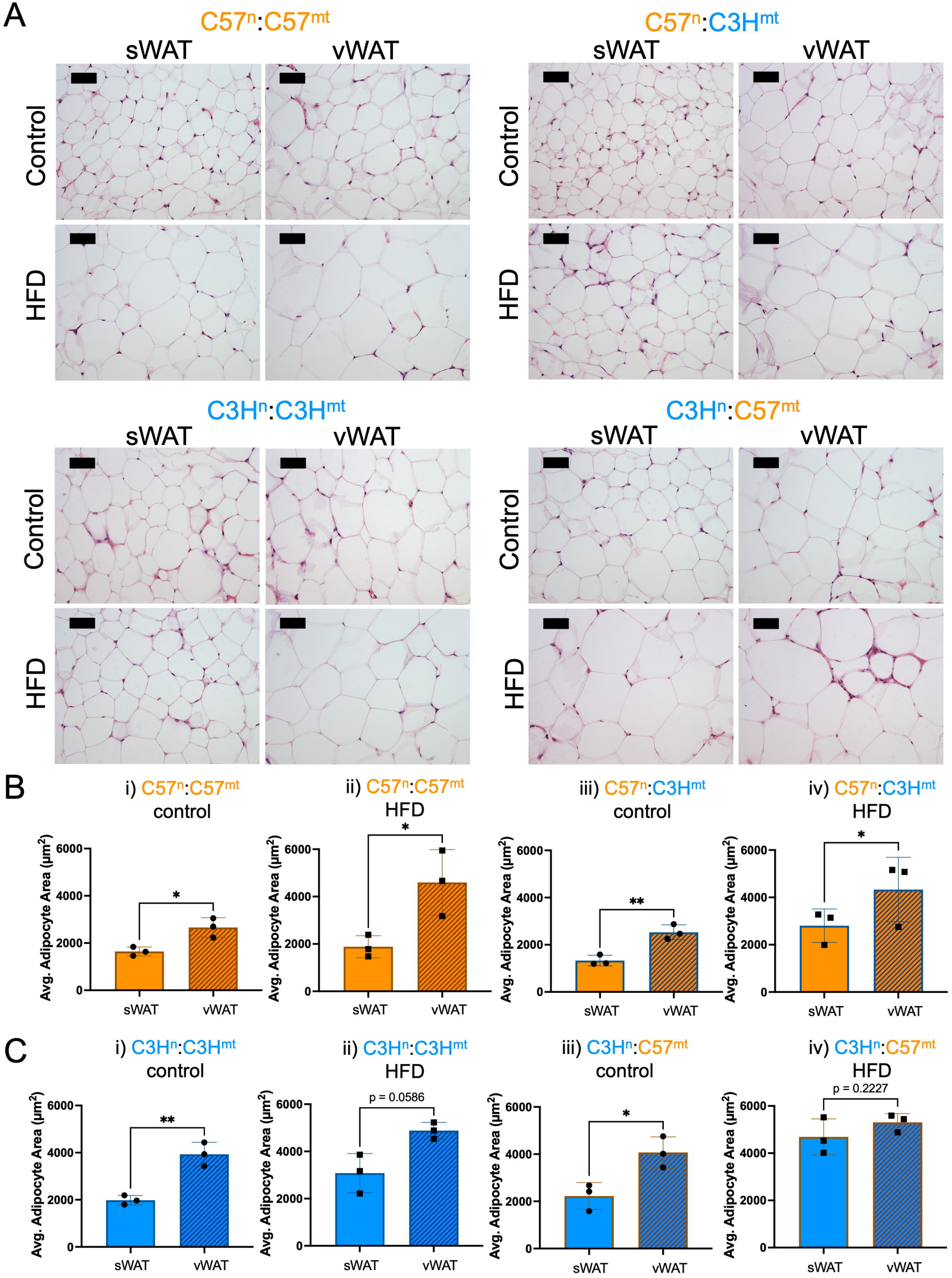
Adipocyte hypertrophy in response to HFD in the MNX mouse model indicates minimal regulation of depot-specific adipocyte area by mtDNA. A. Representative images for sWAT and vWAT from all groups. Hematoxylin & eosin-stained tissues had adipocyte area quantified using the Adiposoft plugin for ImageJ. Scale bars are 50 µm. B/C. Quantification of adipocyte hypertrophy comparing average adipocyte area of sWAT (open bars) and vWAT (striped bars) in C57^n^ (B, orange) and C3H^n^ (C, blue) strains. Data represent n=3 biological replicates per group with the mean result from 5 images per sample. *\*p < 0.05, **p < 0.01. HFD – high-fat diet; MNX – Mitochondrial-Nuclear eXchange; sWAT – subcutaneous white adipose tissue; vWAT– visceral white adipose tissue*

**Table 1.** Differences in adipocyte area between sWAT and vWAT by strain/diet group.

| **Strain** | **Diet** | **Mean Difference in Adipocyte Area (µm<sup>2</sup>)** | **SD** | **p-value** |
|---|---|---|---|---|
| C57 WT | Control | 1014 | 549.3 | 0.0427* |
| C57 WT | HFD | 2714 | 1289 | 0.0338* |
| C57 MNX | Control | 1201 | 120.4 | 0.0017** |
| C57 MNX | HFD | 1528 | 658.0 | 0.0283* |
| C3H WT | Control | 1948 | 310.4 | 0.0042** |
| C3H WT | HFD | 1801 | 1173 | 0.0586 |
| C3H MNX | Control | 1845 | 498.8 | 0.0118* |
| C3H MNX | HFD | 617.6 | 1135 | 0.2227 |

*\*p < 0.05, \*\*p < 0.01.*

Thus, diet-associated changes in depot-specific adipocyte hypertrophy tracked primarily with nuclear background rather than mtDNA. We next tested whether sWAT-versus-vWAT transcriptional differences followed the same pattern.

### RNASeq Analysis

Previously published RNA sequencing data (GSE86826) was accessed and re-analyzed to specifically compare gene expression differences between sWAT and vWAT within each experimental group. **Table 2** summarizes the number of significant DEGs and GO pathways between sWAT and vWAT within each strain and diet group. C57 MNX control mice had the most DEGs (285) and C3H WT HFD-fed mice had the fewest DEGs (14). WAT depots, in terms of gene expression, were generally less distinct in HFD groups (i.e., fewer DEGs between depots than in controls), except in C3H MNX mice. These data were visualized in volcano plots highlighting the top 10 π-scored genes in each comparison (**Figure 2)**.

**Figure 2.**
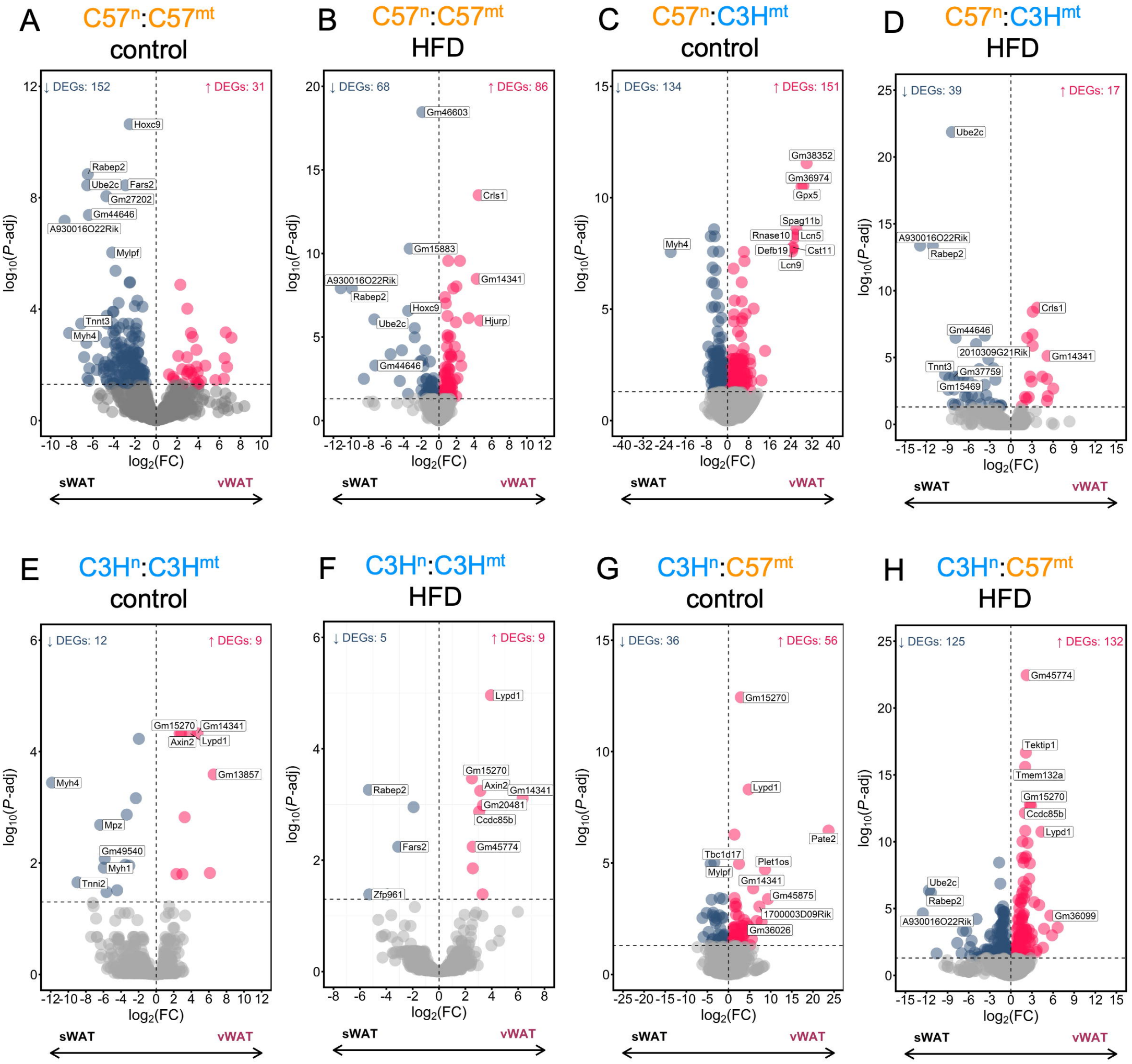
**Depot-specific differential gene expression across strain, mtDNA background, and diet**. Volcano plots show differential gene expression between visceral (vWAT) and subcutaneous (sWAT) adipose tissue within each strain and diet group, with log fold change (log FC; vWAT vs sWAT) plotted against −log adjusted p-value (p-adj). The vertical dashed line indicates log FC = 0, and the horizontal dashed line denotes p-adj = 0.05. Genes significantly upregulated in vWAT are shown in red, and downregulated are shown in blue. The top 10 genes ranked by π-score (integrating statistical significance and effect size) are labelled in each panel. Panels A–H correspond to the indicated strain, mtDNA background, and diet conditions.

**Table 2.** Differentially expressed genes between sWAT and vWAT.

| **Strain** | **Diet** | **# Significant DEGs** | **# Significant pathways** |
|---|---|---|---|
| C57 WT | control | 183 | 19 |
| C57 WT | HFD | 154 | 10<sup>&</sup> |
| C57 MNX | control | 285 | 33* |
| C57 MNX | HFD | 56 | 17 |
| C3H WT | control | 21 | 47 |
| C3H WT | HFD | 14 | 22 |
| C3H MNX | control | 92 | 19 |
| C3H MNX | HFD | 257 | 28 |

*All DEGs are reported with p-adj < 0.05.*
*Significant pathways are reported with p-adj < 0.05 and q-value < 0.1, unless otherwise marked*
*\*p-adj < 0.1; q-value < 0.2*
*<sup>&</sup>p-adj < 0.2; q-value < 0.4*

### Depot-Specific DEGs Ranked by π-Score

Differentially-expressed genes (DEGs) were ranked by π-score (**Equation 1**), which integrates statistical significance (i.e., p-adj) and biological relevance (i.e., log_2_FC) for robust gene prioritization^35^. The top 10 π-scored genes overall and by group and their normalized count data are shown in **Figure 3**. The top 10 π-scored genes between sWAT and vWAT regardless of group included *Rabep2*, *Gm14341*, *Lypd1*, *Ube2c*, *Hoxc9*, *Gm2614*, *Gm20481*, *A830012C17Rik*, *Gm27202*, and *Axin2* (**Figure 3A**). Control-fed C57 WT and C57 MNX mice shared no top-ranked genes, whereas overlap increased during HFD. C3H WT and C3H MNX mice showed limited overlap under control conditions and greater overlap during HFD. *Lypd1* and *Gm15270* were among the top-ranked genes in all C3Hn groups and were consistently downregulated in sWAT. UpSet analyses of all significant DEGs similarly demonstrated both shared and genotype- or diet-specific differences within each nuclear background **(Figures 3J-K)**. Together, these findings indicate that genetic background and diet strongly shape depot-specific expression while retaining a small set of conserved differences.

**Figure 3.**
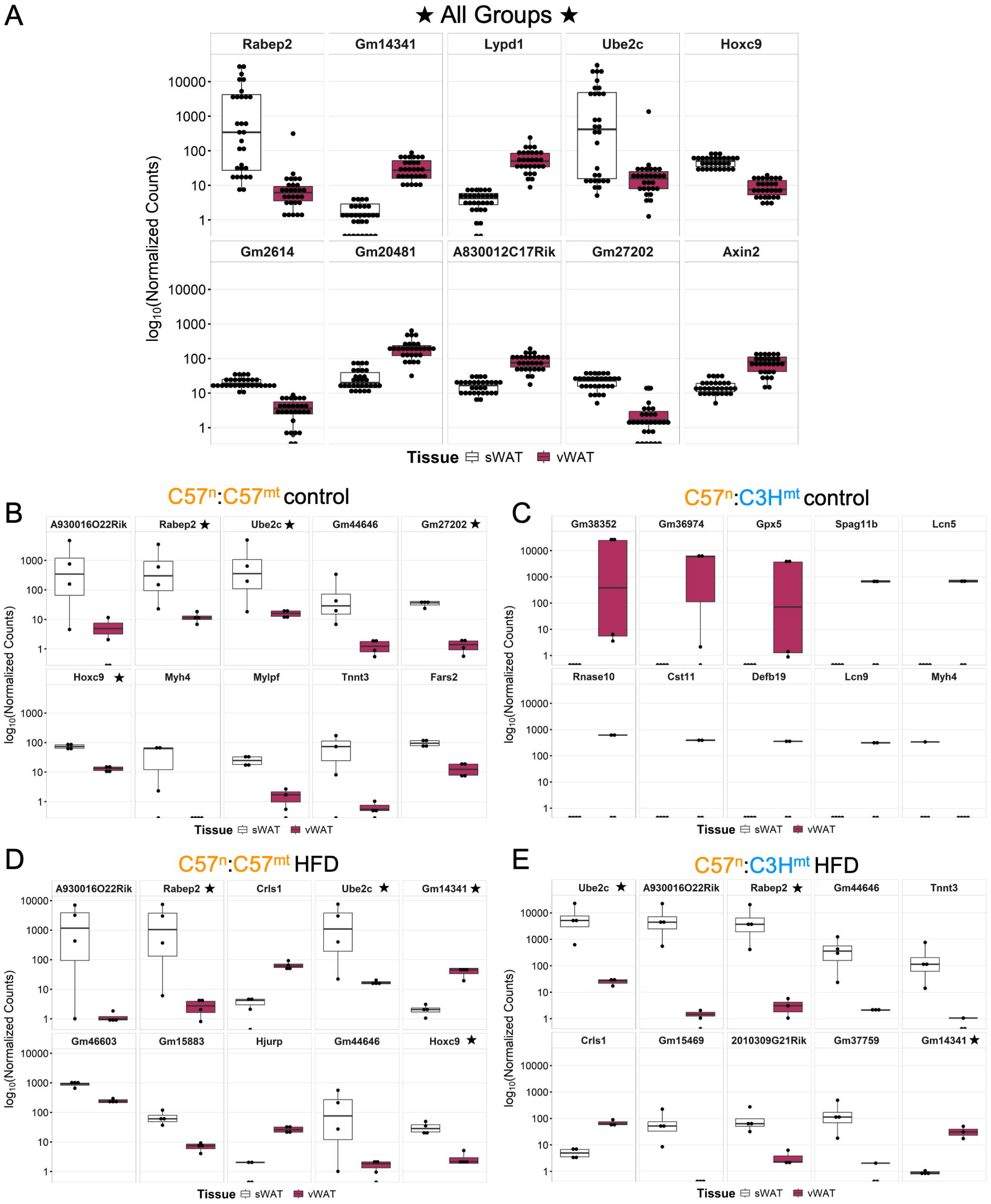
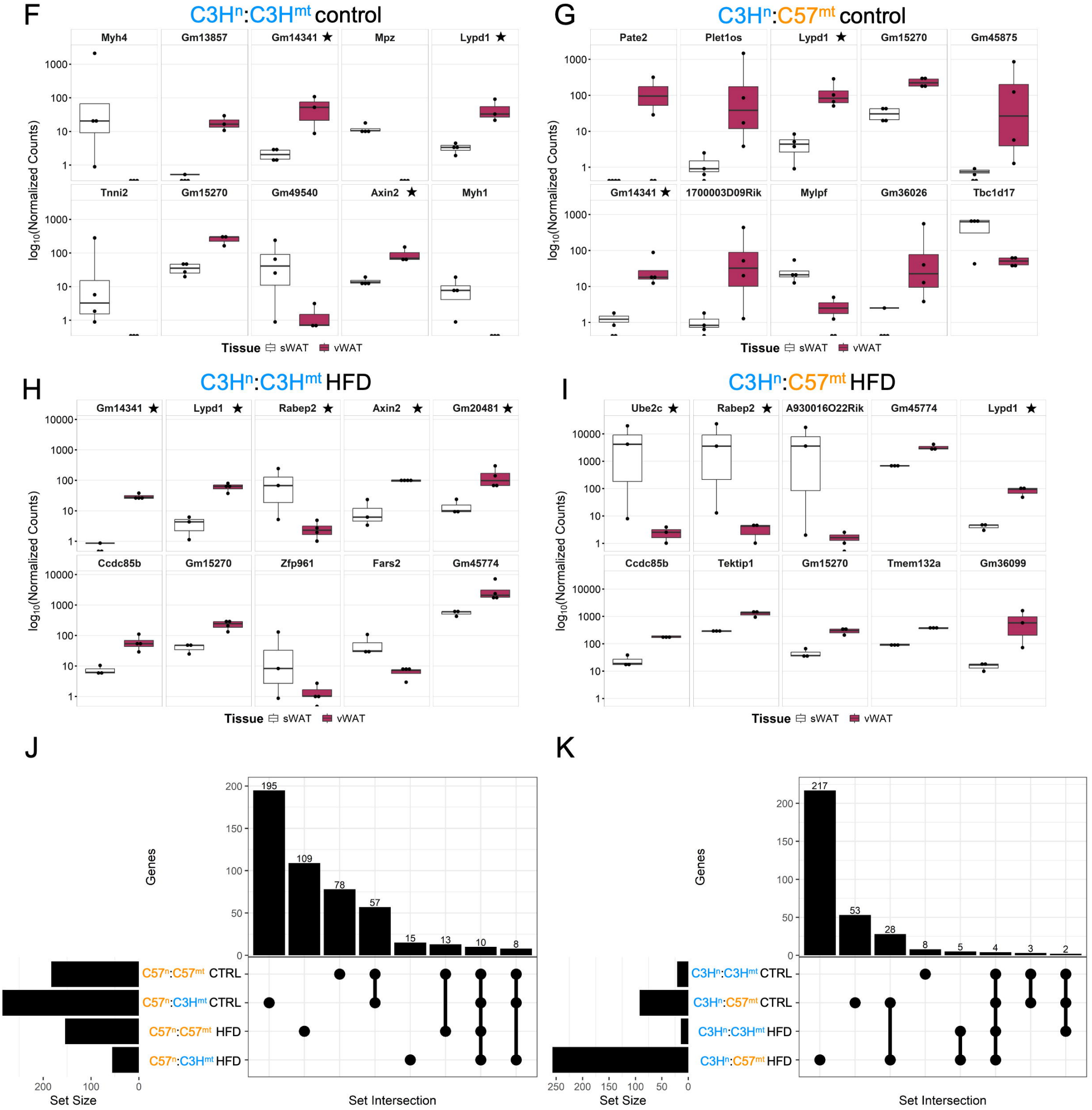
Log_10_-normalized counts of the top 10 π**-ranked genes.** Open (white) and closed (pink) boxes represent sWAT and vWAT counts, respectively. **A.** Top 10 π-ranked genes regardless of strain or diet grouping that had greater than 10 counts in at least half the samples included. Genes from this list that appear in group comparisons are marked by the star symbol. **B.** C57^n^:C57^mt^ WT control. **C.** C57^n^:C3H^mt^ MNX control. **D.** C57^n^:C57^mt^ WT HFD. **E.** C57^n^:C3H^mt^ MNX HFD. **F.** C3H^n^:C3H^mt^ WT control. **G.** C3H^n^:C57^mt^ MNX control. **H.** C3H^n^:C3H^mt^ WT HFD. **I.** C3H^n^:C57^mt^ MNX HFD. **J.** Upset plot of shared significant DEG sets among C57^n^ strain groups. **K.** Upset plot of shared significant DEG sets among C3H^n^ strain groups.

### Biological Pathway Analysis

Pathway enrichment analysis was performed to contextualize depot-specific DEGs across strain, mtDNA background, and diet (**Figures 4-5; Supplementary Figures S2-S5**). Control C57 WT mice showed enrichment of muscle/contraction and membrane lipid biosynthesis pathways (**Figure 4A**). Control C57 MNX mice showed no enrichment at standard thresholds but yielded exploratory immune-related terms (including regulation of T-cell activation) under relaxed cutoffs (*p-adj < 0.1; q-value < 0.2*, **Figure 4B**). Under HFD conditions, C57 WT mice likewise showed no enrichment at standard thresholds; relaxed cutoffs yielded exploratory developmental, glycerolipid biosynthesis, and muscle-related terms **(Figure 4C)**. In contrast, C57 MNX mice showed muscle-system enrichment **(Figure 4D)**, similar to control C57 WT mice.

**Figure 4.**
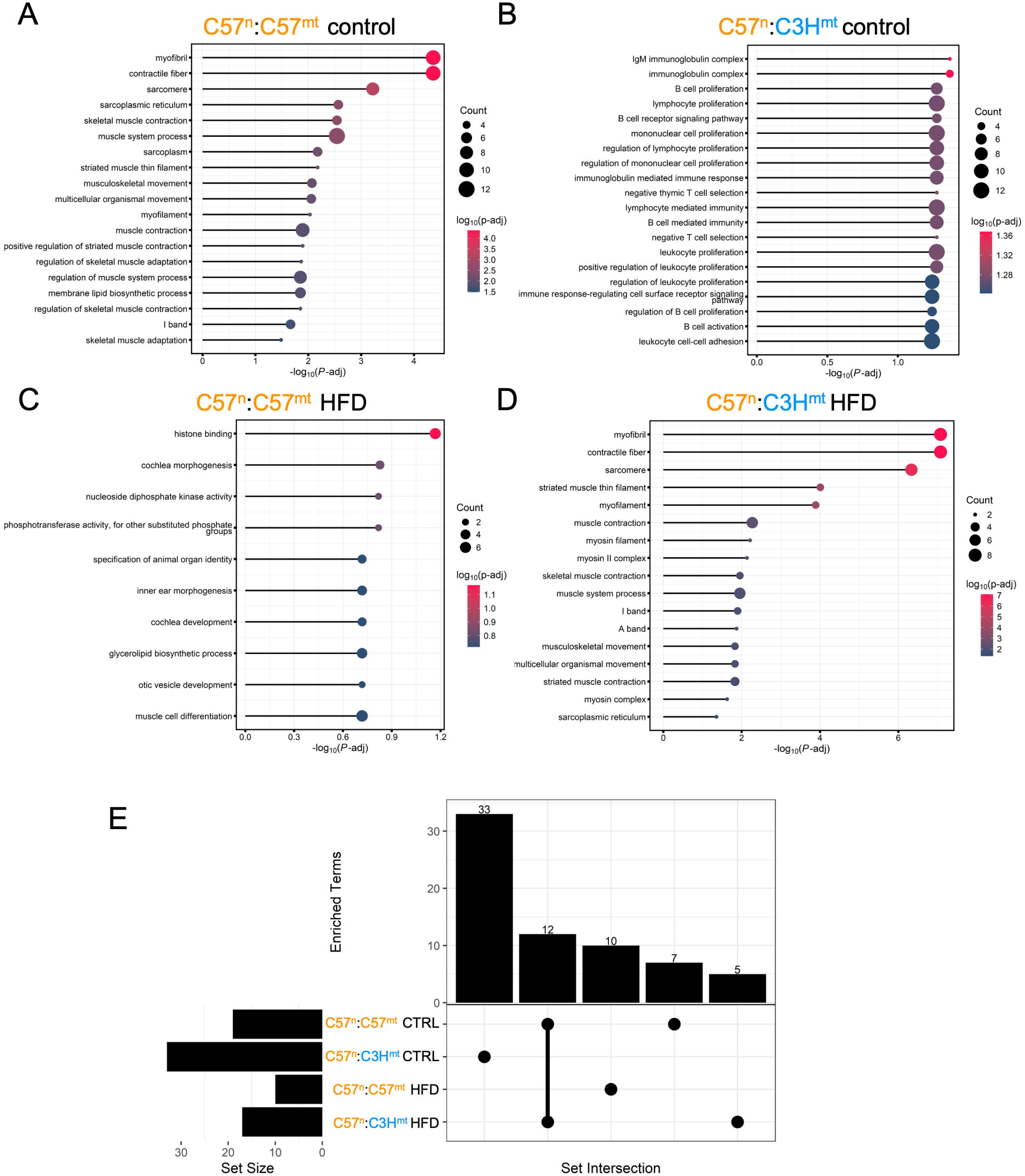
Top 20 GO pathways enriched between sWAT and vWAT of C57^n^ strains reveals overlapping and uniquely enriched pathways depending on strain and diet. Lollipop diagram shows top 20 enriched pathways per group with dot size representing gene counts and colour representing Log_10_(P-adj). A. Control C57^n^:C57^mt^ WT B. Control C57^n^:C3H^mt^ MNX. To generate this data, ClusterProfiler cutoffs were set to *p-adj < 0.1; q-value < 0.2.* C. HFD C57^n^:C57^mt^ WT. To generate this data, ClusterProfiler cutoffs were set to *p-adj < 0.2; q-value < 0.4.* D. HFD C57^n^:C3H^mt^ MNX E. Upset plot shows intersecting GO pathway sets across groups.

**Figure 5.**
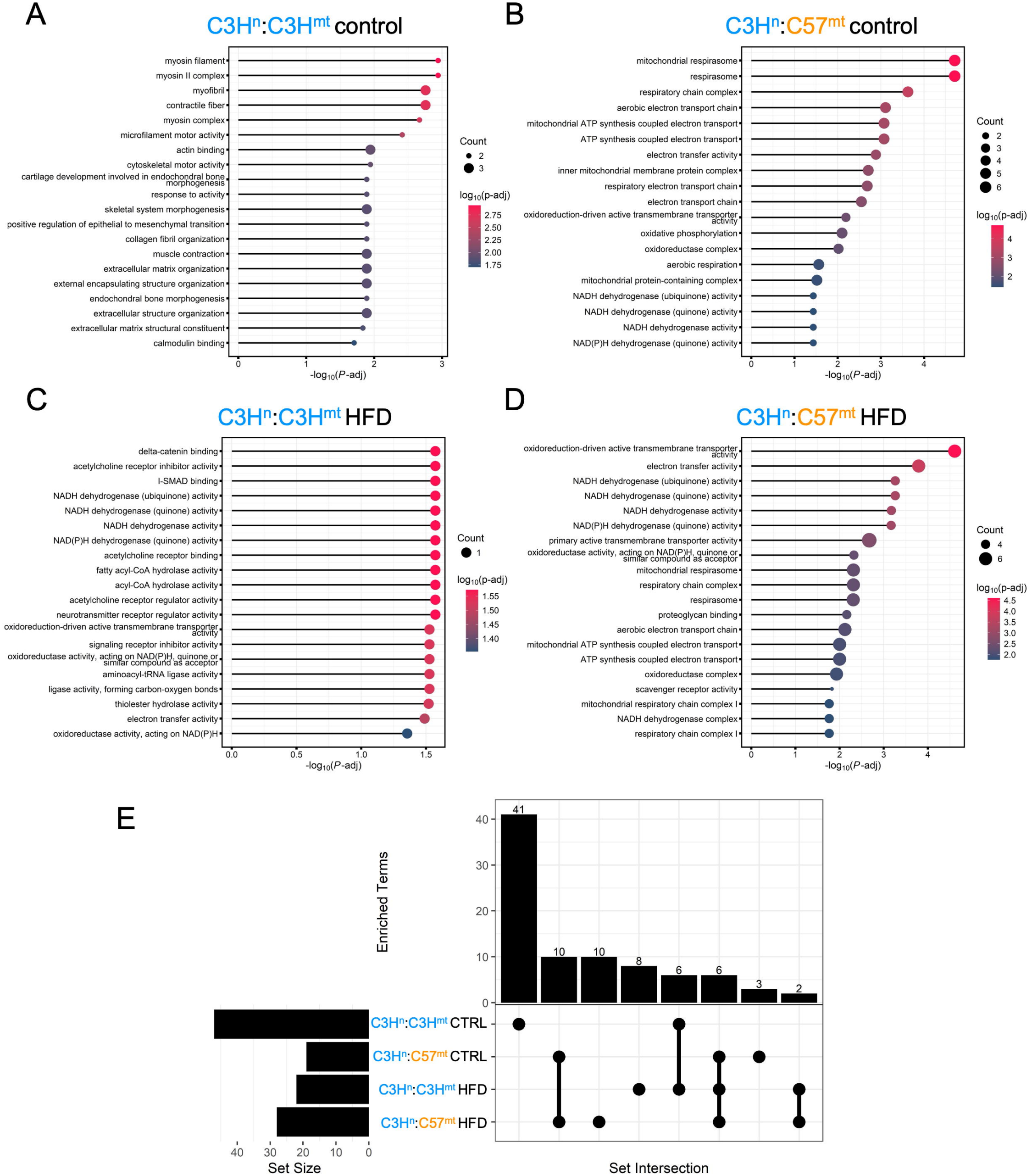
Top 20 GO pathways enriched between sWAT and vWAT of C3H^n^ strains reveals overlapping and uniquely enriched pathways depending on strain and diet. Lollipop diagram shows top 20 enriched pathways per group with dot size representing gene counts and colour representing Log_10_(P-adj). A. Control C3H^n^:C3H^mt^ WT B. Control C3H^n^:C57^mt^ MNX C. HFD C3H^n^:C3H^mt^ WT D. HFD C3H^n^:C57^mt^ MNX E. Upset plot shows intersecting GO pathway sets across groups.

In control C3H WT mice, enriched pathways involved muscle/contraction and extracellular matrix (ECM) organization (**Figure 5A**), whereas control C3H MNX mice showed mitochondrial respiratory chain enrichment involving *mt-Nd2*, *mt-Nd4*, and *mt-Cytb* (**Figure 5B**).

Under HFD conditions, the NADH dehydrogenase activity term in C3H WT mice was driven solely by increased sWAT *mt-Nd5*, with additional sparse terms (**Figure 5C**). C3H MNX mice retained respiratory chain enrichment involving both nuclear- and mitochondrial-encoded genes (**Figure 5D**). Across groups, overlap among enriched pathways was limited (**Figure 4E**, **Figure 5E**).

Analysis of DEGs unique to HFD **(Figure 6)** identified exploratory developmental and ECM terms in C57 WT mice **(Figure 6A)**; muscle/contractile terms in C57 MNX mice **(Figure 6B)**; sparse *Acot11-* and *Fars2-*driven metabolic terms in C3H WT mice **(Figure 6C)**; and proteoglycan-binding and scavenger-receptor terms in C3H MNX mice **(Figure 6D)**. The C57 WT analysis required relaxed thresholds, and each C3H WT term was driven by a single gene; these findings should therefore be considered exploratory.

**Figure 6.**
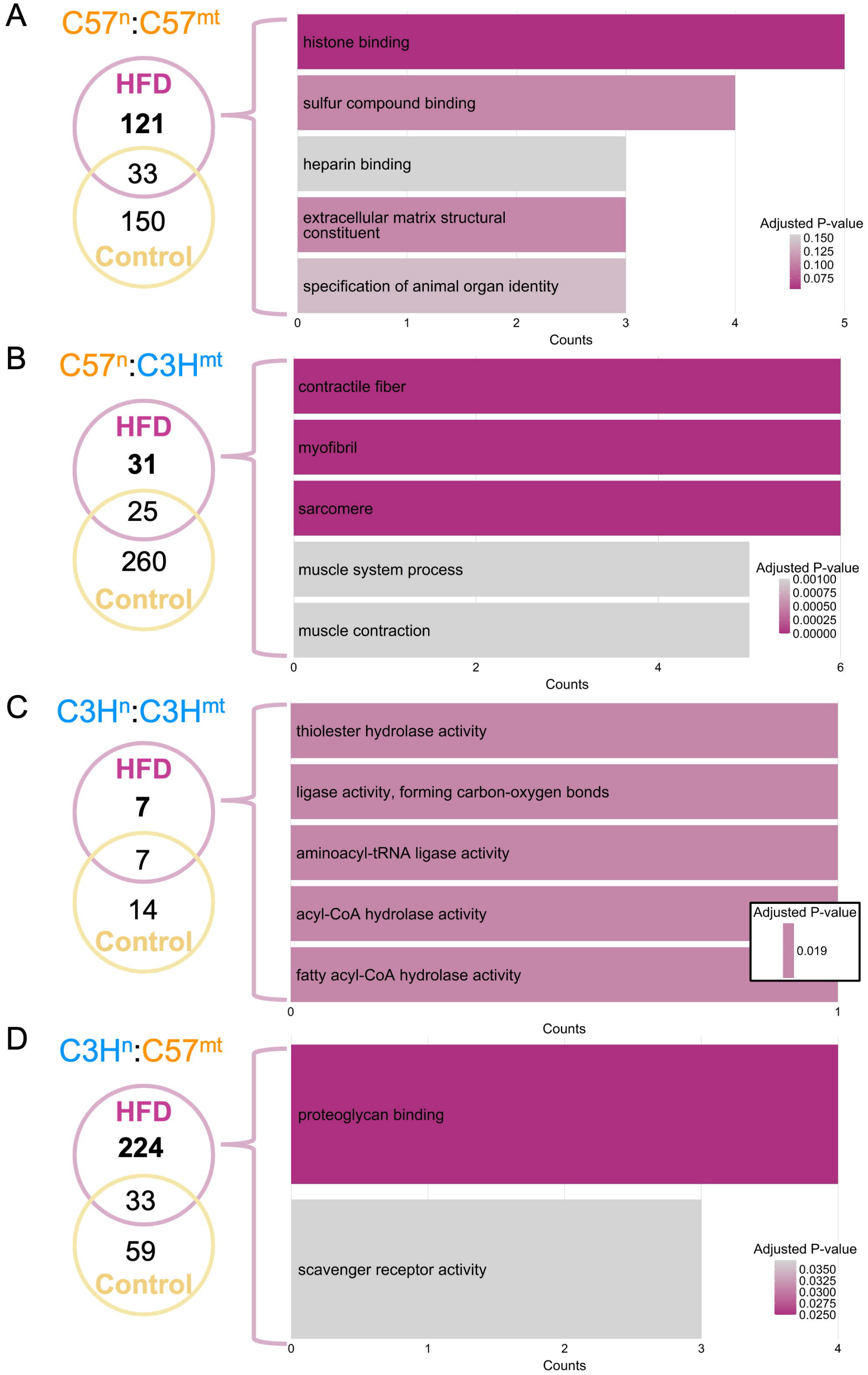
Top 5 GO terms uniquely enriched between sWAT and vWAT on HFD. Venn diagrams show unique and shared DEGs between sWAT and vWAT on control or HFD. Pathway analysis was run on only the DEGs unique to the HFD group. Bar diagrams show the top 5 pathways with the x-axis showing counts of genes involved in each and colour of the bar representing adjusted p-value as shown in the legend on each. **A.** C57^n^:C57^mt^ WT. To generate this data, ClusterProfiler cutoffs were set to *p-adj < 0.2 and q-value < 0.4*. **B.** C57^n^:C3H^mt^ MNX **C.** C3H^n^:C3H^mt^ WT **D.** C3H^n^:C57^mt^ MNX.

## Discussion

Depot-specific differences in adipose tissue function have gained increasing attention due to the heterogenous pathogenicity identified between different WAT depots^4,5,36,37^. While mtDNA signature has been shown to exert robust effects on gene expression within a WAT depot in response to dietary stress^27^, the influence of mtDNA in depot distinctness is largely unknown. The MNX mouse model, which allows for isolation of mtDNA-driven effects, was used to address this knowledge gap by assessing morphological and transcriptomic differences between sWAT and vWAT. Murine epididymal WAT is an intra-abdominal gonadal fat depot with no direct equivalent in humans and differs from human visceral depots in features including venous drainage^38^. Accordingly, findings from the epididymal depot should not be directly generalized to human vWAT. In this study, generally depot-specific adipocyte hypertrophy was primarily driven by nuclear genetics, while transcriptomic signatures distinguishing sWAT from vWAT were more heavily influenced by nDNA:mtDNA mismatch.

With respect to adipocyte morphology, vWAT adipocytes were generally larger than sWAT adipocytes across groups, although this difference did not reach significance in HFD-fed C3H WT and C3H MNX mice. This overall pattern is consistent with the greater hypertrophic burden typically attributed to visceral depots in mice^39–41^ and suggests that depot location exerts a considerable effect on adipocyte morphology across genetic backgrounds. Under HFD, the difference between sWAT and vWAT adipocyte area was larger in both C57n strains and smaller in both C3Hn strains than under control conditions, irrespective of mtDNA background. Together, these patterns suggest that depot-specific changes in adipocyte area are more strongly associated with nuclear than mitochondrial genetics in this model. Adipocyte size may nevertheless have functional consequences: Zhang et al. correlated adipocyte volume with leptin mRNA expression across depots in lean mice^39^. Conversely, Yin et al. reported that adipocyte mitochondrial function is reduced in obesity, independent of adipocyte size or depot^42^, suggesting that mitochondrial influence may relate more to overall adiposity than depot-specific hypertrophy.

Physiologic adipose tissue expansion is characterized by balanced hyperplasia and hypertrophy. Hyperplasia generates smaller, insulin-sensitive adipocytes that preserve metabolic function through recruitment of adipose precursor cells, a proportionate angiogenic response, appropriate ECM remodelling, and minimal inflammation^43,44^. Hypertrophic expansion of adipocytes also accounts for excess energy. Oxygen diffusion is reduced in large adipocytes creating mild local hypoxia that can trigger angiogenesis, ECM remodelling, and adipogenesis via adipocyte paracrine signalling to allow for further expansion^45^. However, unresolved hypoxic conditions due to hypertrophic expansion can cause adipocyte death, subsequent recruitment of M1 macrophages and low-grade inflammation that can trigger events that lead to adipose tissue fibrosis^45,46^. There is an inverse relationship between hypertrophy and fibrosis, which in some cases can promote reciprocal hyperplasia that has beneficial effects on systemic metabolism,^47^ or in others can limit the storage capacity of lipids in adipose tissue and promote ectopic deposition of fat in other organs^46,48^. So, while structural plasticity in the form of hypertrophy is essential for adipose tissue homeostasis and maintaining whole body metabolism, in obesity excessive hypertrophic expansion, particularly in vWAT^6^, is often associated with these negative consequences that contribute to insulin-resistance and systemic metabolic dysfunction^43,44,49,50^. Because fibrosis, adipose tissue inflammation, and insulin sensitivity were not directly assessed in this cohort, adipocyte area alone cannot establish the metabolic consequences of the observed depot differences. The CMD-resistant C3H^n^ strains maintained a more balanced pattern of depot hypertrophy on HFD, whereas the CMD-prone C57^n^ strains showed a greater relative expansion of vWAT adipocyte area compared with sWAT. Because adipose tissue can expand through both hypertrophy and hyperplasia, the absence of depot mass data limits inference about how each strain accommodates excess dietary fat. In particular, unchanged sWAT adipocyte area in C57^n^ strains does not distinguish between reduced expandability and compensatory hyperplasia. As well, adipose tissue expansion via hyperplasia and hypertrophy occurs at different rates in mouse sWAT and vWAT, with vWAT undergoing hyperplastic expansion and sWAT expanding via hypertrophy after one week of HFD, but the opposite patterns occurring after eight weeks of HFD^51,52^. In this study mice were exposed to HFD for six weeks, but results could vary if diet exposure time was longer or shorter. Additionally, Medrikova et al. describe sex differences in the expandability of WAT depots related to reduced immune cell infiltration, lower hepatic fat deposition, and improved insulin sensitivity in females^40^. The present study was limited to a small cohort of male mice, but future work should assess biological sex in this context.

In addition to adipocyte hypertrophy, we also assessed transcriptomic differences between adipose depots within group. All groups demonstrated differential gene expression between sWAT and vWAT, but the extent of these differences varied markedly across strains. On control diet, C57 WT and C57 MNX mice had the greatest number of DEGs between their sWAT and vWAT depots, whereas C3H WT and C3H MNX mice had the least. All strains, except C3H MNX, had less DEGs between sWAT and vWAT when fed HFD. This pattern of partial transcriptional convergence of sWAT and vWAT under HFD in most genetic backgrounds, did not necessarily parallel morphological convergence.

On control diet, both WT strains showed evidence of structural pathways distinguishing sWAT from vWAT, including enrichment of muscle-associated gene sets in sWAT. Because these pathways are driven by canonical muscle-associated genes, it remains unclear whether they reflect adipocyte biology or differences in tissue cellular composition between depots; although, contamination from adjacent inguinal muscle cannot be excluded. The broader pathway context differed by strain, with C57 WT mice showing signatures related to membrane lipid biosynthesis and C3H WT mice exhibiting differential enrichment of ECM maintenance and developmental pathways. It has been documented that sWAT has higher levels of type I collagen fibrils than vWAT and that depot-specific ECM remodelling occurs^36,53^, consistent with our transcriptomic findings in C3H WT control mice. Overall, even in the absence of nuclear-mitochondrial genetic mismatch, depot identity is not fixed across genetic backgrounds but instead reflects strain-specific transcriptional signatures.

Upon HFD exposure, transcriptomic distinctness between sWAT and vWAT in this cohort is blunted (i.e. there are less DEGs on HFD). HFD-fed C57 WT DEGs did not cluster into significantly enriched pathways under the primary significance thresholds. Under less stringent conditions, HFD-fed C57 WT mice showed enrichment of developmental and glycerolipid biosynthetic gene sets; muscle-associated genes were also enriched in sWAT of this group. Because these enrichment results emerged only under relaxed thresholds, they should be considered exploratory. In HFD-fed C3H WT mice, enrichment results were sparse and driven by single genes, therefore, these pathway-level inferences should be interpreted cautiously. For example, *Axin2* and *Acot11* were differentially regulated and are involved in developmental pathways and fatty acid metabolism, respectively. These mice also had enrichment of *mt-Nd5* in their sWAT, an mtDNA-encoded structural subunit of the ETC complex I.

Nuclear-mitochondrial genetic mismatch had a profound impact on depot-specific gene expression, whereby control C57 MNX and C3H MNX had entirely distinct enriched pathways and exhibited very little overlap in the top DEGs compared to their nuclear-DNA matched strains. Despite the large number of DEGs in control C57 MNX mice, these changes did not cluster into coherent enriched pathways under the primary significance thresholds, suggesting a broad but diffuse depot-specific transcriptional shift; under less stringent parameters, C57 MNX mice showed enriched pathways involved in innate and adaptive immunity driven largely by upregulation of genes in the sWAT depot. Because these enrichment results emerged only under relaxed thresholds, they should be considered exploratory. There are documented differences in inflammation and immune infiltration amongst adipose depots^4^, however, the genes in question were mostly upregulated in sWAT. While these genes were broadly involved immune activity, they are not unilaterally pro-inflammatory and may reflect greater immune cell infiltration and regulation but not necessarily greater inflammation in this depot, especially in the control-diet fed group with relaxed significance thresholds applied. On HFD, C57 MNX mice exhibited enriched pathways related to muscle system processes, similar to control C57 WT mice. On the C57 nuclear background, mtDNA substitution appeared to reshape which transcriptional differences distinguished the depots without clearly altering the overall pattern of depot hypertrophy.

Conversely, C3H MNX mice, regardless of diet, had increased expression of genes involved in mitochondrial respiration in their sWAT depot, with a slight bias toward genes encoding complex I of the ETC. The genes driving these enriched pathways are encoded by both nuclear and mtDNA. Other mitochondrial complexes with gene enrichment in C3H MNX include *Sdha* of complex II, *Cytb* of complex III, and *Cox1* and *Cox8b* of complex IV. In HFD-fed C3H MNX mice, the nuclear-encoded Ndufs2 was downregulated in sWAT while mtDNA-encoded mt-Nd genes were upregulated. Identified as the oxygen sensing subunit of complex I in pulmonary vasculature^54^, the selective downregulation of *Ndufs2* in HFD-fed C3H MNX mice, despite upregulation of several mtDNA-encoded complex I subunits, may reflect altered complex I remodeling or stoichiometry under nutrient stress. Functional assays would be required to determine whether this pattern has consequences for respiration, ROS generation, or oxygen sensing.

Although many depot-specific transcriptional changes were genotype-specific, several recurring themes emerged across comparisons, including developmental regulation, mitochondrial gene expression, and repeated appearance of poorly characterized non-coding transcripts or predicted genes among the highest-ranked genes. This underscores that depot-specific adipocyte size and depot-specific gene expression may be regulated through overlapping but partially independent mechanisms. However, transcriptomic analyses do not establish functional consequences of the observed depot-specific gene expression differences; therefore, target validation of specific gene and protein targets should be performed to confirm these findings.

## Conclusions and Limitations

These findings demonstrate that depot-specific adipocyte morphology and gene expression are shaped by interactions among nuclear genetic background, mtDNA signature, and dietary stress. While differences in adipocyte hypertrophy between sWAT and vWAT were more strongly associated with nuclear genotype, nuclear-mitochondrial mismatch produced marked, tissue-specific transcriptomic changes, particularly in mitochondrial and developmental pathways. Together, these results support a role for ‘Mito-Mendelian’ interactions in adipose tissue biology and identify candidate pathways for future functional investigation. The present study is constrained by several limitations, including the small sample size of the available dataset, the absence of independent target validation or functional assessment of the RNASeq findings, and the availability of data from male mice only. Accordingly, the pathway-level findings should be considered exploratory and hypothesis-generating. Lastly, because these analyses were performed in intact tissues from whole animals, the present study cannot distinguish adipose-intrinsic effects from systemic neural or endocrine regulation; studies in primary adipocytes would be required to establish cell-autonomous regulation.

## Acknowledgements

This original work where all data (published and previously unpublished) were collected was funded by National Institutes of Health grants R01 HL94518 (SWB) and R01 HL103859 (SWB), and an American Heart Association Pre-doctoral Fellowship11PRE7650033 (KDS). The analyses and discussion that are subject of this manuscript were completed with the following funding support: CIHR Project Grant 190103 (KDS), Tier II Canada Research Chair CRC-2020-00192 (KDS), the Canada Foundation for Innovation John R. Evans Leaders Fund #41511 (KDS), Garfield Kelly Cardiovascular Research and Development Fund (KDS), Queen’s University Faculty of Health Sciences and Queen’s University Department of Medicine. The authors wish to thank Dr. Scott Ballinger at University of Alabama Birmingham for his kind gift of founding female MNX mice to establish a colony at Queen’s University.

## Author Contributions

**MSW**: Data curation, Formal Analysis, Investigation, Methodology, Visualization, Writing – original draft, Writing – review and editing. **AS:** Formal Analysis, Investigation, Methodology, Visualization, Writing – review and editing. **JLT:** Investigation, Writing – original draft, Writing – review and editing. **JSK:** Formal Analysis. **CCTH:** Conceptualization, Resources, Methodology, Writing – review and editing, Supervision. **SWB:** Conceptualization, Methodology, Resources, Funding acquisition, Writing – review and editing, Supervision. **KJD-S:** Conceptualization, Investigation, Methodology, Resources, Funding acquisition, Writing – review and editing, Supervision.

## Data Availability Statement

The transcriptomic data that support the findings of this study are openly available in NCBI Gene Expression Omnibus at https://www.ncbi.nlm.nih.gov/gds, reference number GSE86826; histology data from the corresponding author, KJD-S, upon reasonable request.

## Supplementary Figures

The supplementary file contains five figures providing additional context for the mouse model and gene-level detail underlying the pathway enrichment analyses.

**Supplementary Figure S1.** Overview of mitochondrial–nuclear exchange mouse generation and the mitochondrial genetic differences between the parental C57BL/6J and C3H/HeN strains.

**Supplementary Figure S2.** Gene expression patterns and overlap among gene sets underlying enriched pathways in subcutaneous versus epididymal WAT of control-fed C57 nuclear-background mice.

**Supplementary Figure S3.** Gene expression patterns and overlap among gene sets underlying enriched pathways in subcutaneous versus epididymal WAT of high-fat-diet-fed C57 nuclear-background mice.

**Supplementary Figure S4.** Gene expression patterns and overlap among gene sets underlying enriched pathways in subcutaneous versus epididymal WAT of control-fed C3H nuclear-background mice.

**Supplementary Figure S5.** Gene expression patterns and overlap among gene sets underlying enriched pathways in subcutaneous versus epididymal WAT of high-fat-diet-fed C3H nuclear-background mice.

