## Supplementary Figures for "Nuclear-Mitochondrial DNA Mismatch Induces Depot-Specific Gene Expression in White Adipose Tissue of Male Mice"

A	B

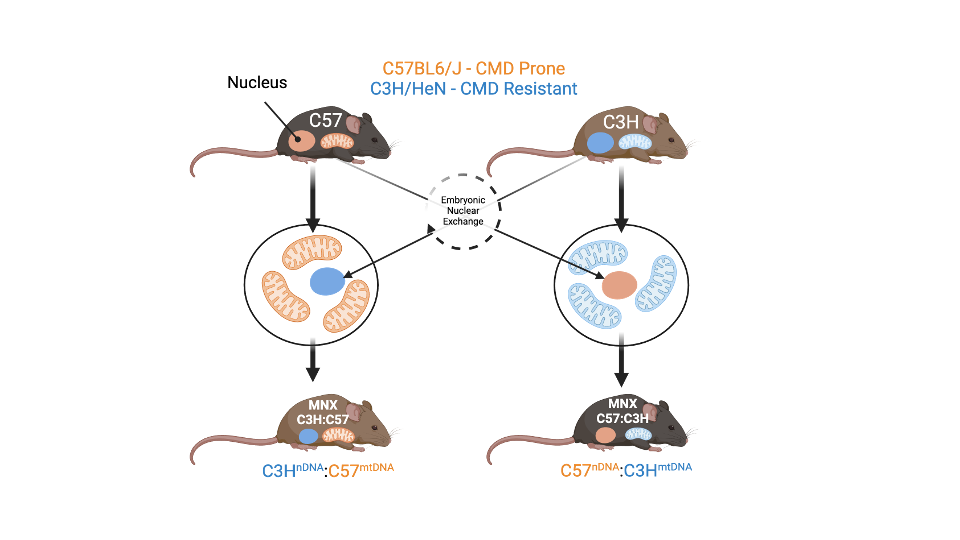

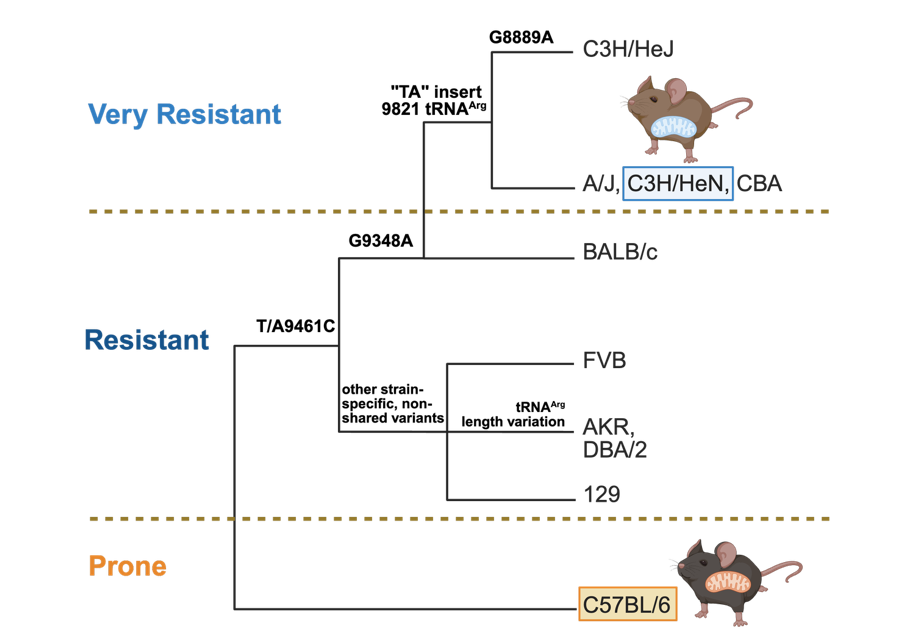

**Supplementary Figure 1. Mitochondrial Nuclear eXchange (MNX) mouse model of CMD. A)** Schematic showing MNX mouse generation via embryonic pronuclear exchange. Fertilized oocytes from C57 (orange) and C3H (blue) mice were collected and pronuclei removed. The pronuclei from C57 cells were injected into the enucleated C3H cells. The fertilized oocytes were then implanted into a surrogate female to generate the C57^n^:C3H^mt^ MNX mice. The reciprocal procedure generated the C3H^n^:C57^mt^ MNX mice. **B)** Mitochondrial phylogeny of laboratory mice segregated by metabolic disease susceptibility. Phylogenetic tree of murine mtDNA showing sequence differences between C3H and C57 mice, indicated in blue and orange, respectively. Yellow dotted lines segregate strains based on metabolic disease susceptibility, showing that C57 mice are prone to diet-induced CMD, while C3H mice are very resistant. *Panel A adapted from Shastry et al., Redox Biol. 2025 Feb 14;81:103541. Doi:* [*10.1016/j.redox.2025.103541*](https://doi.org/10.1016/j.redox.2025.103541)*.*

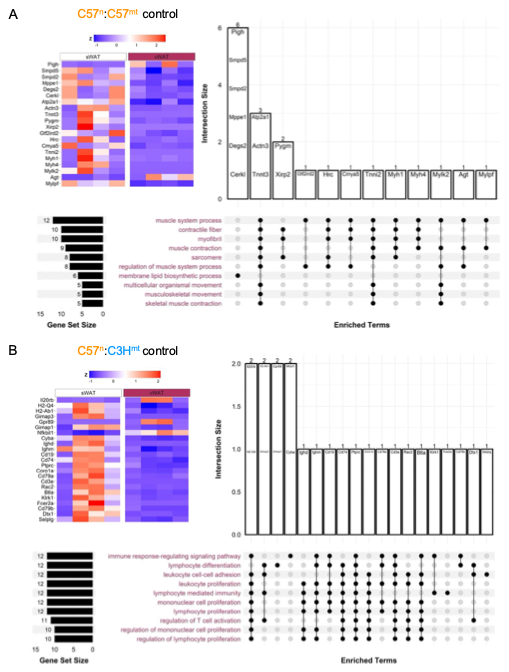

**Supplementary Figure 2. Differential pathway regulation between sWAT and vWAT of control C57^n^ mice.** Heat map and Upset plot of gene expression and set intersections. The heat map displays z-score-normalized expression values for genes displayed in the Upset plot, with red and blue indicating higher expression and lower expression, respectively. Upset plot shows the size of individual gene sets (left bars) for each pathway and the size of each gene set intersection (top bars), with connected dots indicating set membership for each intersection. The top bars list which gene sets are involved in each intersection. **A.** Control C57^n^:C57^mt^ WT. **B.** Control C57^n^:C3H^mt^ MNX. To generate this data, ClusterProfiler cutoffs were set to *p-adj < 0.1; q-value < 0.2.*

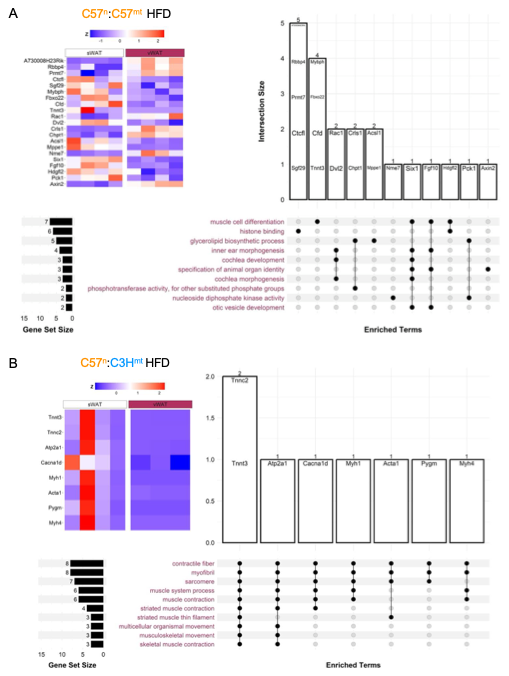

**Supplementary Figure 3. Differential pathway regulation between sWAT and vWAT of HFD C57^n^ mice.** Heat map and Upset plot of gene expression and set intersections. The heat map displays z-score-normalized expression values for genes displayed in the UpSet plot, with red and blue indicating higher expression and lower expression, respectively. Upset plot shows the size of individual gene sets (left bars) for each pathway and the size of each gene set intersection (top bars), with connected dots indicating set membership for each intersection. The top bars list which gene sets are involved in each intersection. **A.** HFD C57^n^:C57^mt^ WT. To generate this data, ClusterProfiler cutoffs were set to *p-adj < 0.2; q-value < 0.4.* **B.** HFD C57^n^:C3H^mt^ MNX.

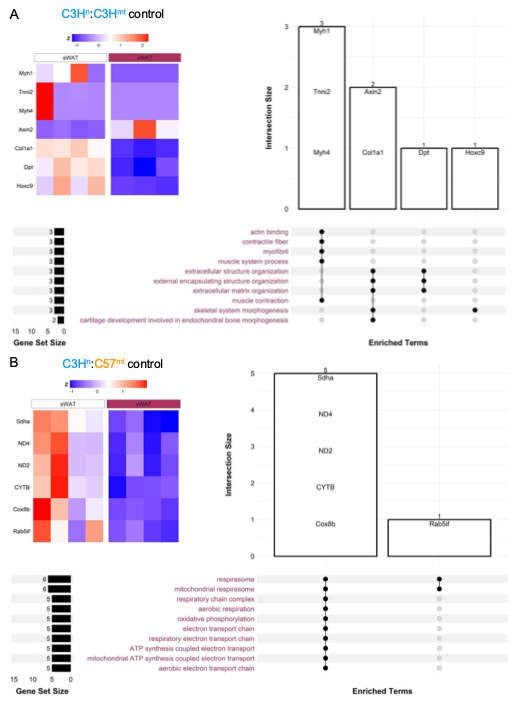

**Supplementary Figure 4. Differential pathway regulation between sWAT and vWAT of Control C3H^n^ mice.** Heat map and Upset plot of gene expression and set intersections. The heat map displays z-score-normalized expression values for genes displayed in the Upset plot, with red and blue indicating higher expression and lower expression, respectively. Upset plot shows the size of individual gene sets (left bars) for each pathway and the size of each gene set intersection (top bars), with connected dots indicating set membership for each intersection. The top bars list which gene sets are involved in each intersection. **A.** Control C3H^n^:C3H^mt^ WT. **B.** Control C3H^n^:C57^mt^ MNX.

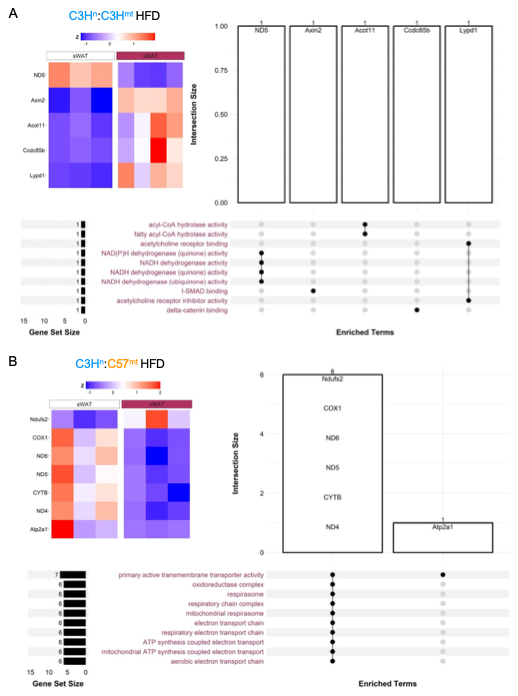

**Supplementary Figure 5. Differential pathway regulation between sWAT and vWAT of HFD C3H^n^ mice.** Heat map and Upset plot of gene expression and set intersections. The heat map displays z-score-normalized expression values for genes displayed in the Upset plot, with red and blue indicating higher expression and lower expression, respectively. Upset plot shows the size of individual gene sets (left bars) for each pathway and the size of each gene set intersection (top bars), with connected dots indicating set membership for each intersection. The top bars list which gene sets are involved in each intersection. **A.** HFD C3H^n^:C3H^mt^ WT. **B.** HFD C3H^n^:C57^mt^ MNX.
